# Postnatal *TBL1XR1* gene replacement improves social interaction and sleep in mice and reveals a candidate EEG biomarker

**DOI:** 10.64898/2026.12.22.776241

**Authors:** Chengjie Yu, Zhuolei Jiao, Tianshu Li, Shu Wang, Gongjia Tao, Yiting Yuan, Yuefang Zhang, Shiqing Cai, Zilong Qiu

## Abstract

Pathogenic variants in *TBL1XR1* cause a neurodevelopmental disorder characterized by developmental delay and intellectual disability. We tested whether postnatal gene replacement could ameliorate the effects of *TBL1XR1* haploinsufficiency in mice. Mice heterozygous for a deletion of *Tbl1xr1* exon 5 retained social preference but engaged less in direct social interaction than wild-type littermates. Intravenous delivery of human *TBL1XR1* via a BBB-crossing adeno-associated virus vector on postnatal day 28 increased interaction time with familiar and unfamiliar partners. Heterozygous mice also showed excessive wakefulness during the light phase. Gene replacement treatment reduced light-phase wakefulness by approximately 17 percentage points and partially restored both non–rapid eye movement and rapid eye movement sleep. Parvalbumin-positive cell density was reduced in five of 18 cortical regions in heterozygous mice. Gene replacement increased this density in all five regions and two others. Treatment also reduced excess gamma power during quiet wakefulness and social interaction. These findings support the therapeutic potential of postnatal TBL1XR1 gene replacement in mice and identify the gamma power measured by resting-state EEG as a candidate pharmacodynamic biomarker.

## Introduction

Heterozygous pathogenic variants in *TBL1XR1* cause a neurodevelopmental disorder characterized by delayed language and motor development, intellectual disability, and hypotonia. Some affected children also have autism spectrum disorder or epilepsy.^1,2^ In a survey of 41 affected individuals, caregivers reported repetitive behaviors in 20 and sleep disturbances in more than half. The median age at genetic diagnosis was 5 years.^3^ This interval between symptom recognition and molecular diagnosis makes the timing of gene therapy a central clinical question.

*TBL1XR1* encodes TBLR1, a subunit of the nuclear receptor corepressor (NCoR) complex. TBLR1 binds MeCP2 and links the chromatin regulators ANKRD11 and SETD5 to NCoR.^4,5^ Some pathogenic missense variants disrupt specific interactions,^4,5^ whereas the p.Tyr446Cys variant associated with Pierpont syndrome permits assembly into the core complex.^6^ Frameshift variants and deletions encompassing *TBL1XR1* as the sole coding gene support haploinsufficiency in a subset of patients (Supp Tab 1).^1,7,8^

Mice lacking detectable brain TBL1XR1 show reduced social interaction and increased spontaneous excitatory synaptic activity in the cortex. Reintroducing *Tbl1xr1* into mutant neural stem cells in culture corrected defects in proliferation and differentiation.^9^ Whether supplementation in differentiated neurons can improve behavior and sleep in vivo remains unclear.

Postnatal gene restoration improved behavior and electroencephalographic (EEG) measures in mouse models of Pitt–Hopkins syndrome and *CSNK2B* haploinsufficiency.^10,11^ We therefore tested whether postnatal delivery of human *TBL1XR1* could improve social interaction and sleep in heterozygous mice. We also examined cortical immunolabeling and asked which EEG measures responded to treatment across behavioral states.

## Results

### Heterozygous mice show reduced direct social interaction despite preserved social preference

TBL1XR1 immunoreactivity was widespread in the mouse forebrain, including the cortex, hippocampus, and ventral forebrain (Figures 1A and 1B). To examine the behavioral consequences of reduced gene dosage, we compared mice heterozygous for a deletion of *Tbl1xr1* exon 5 (HET) with wild-type (WT) littermates (Figure 1C).

**Figure 1.**
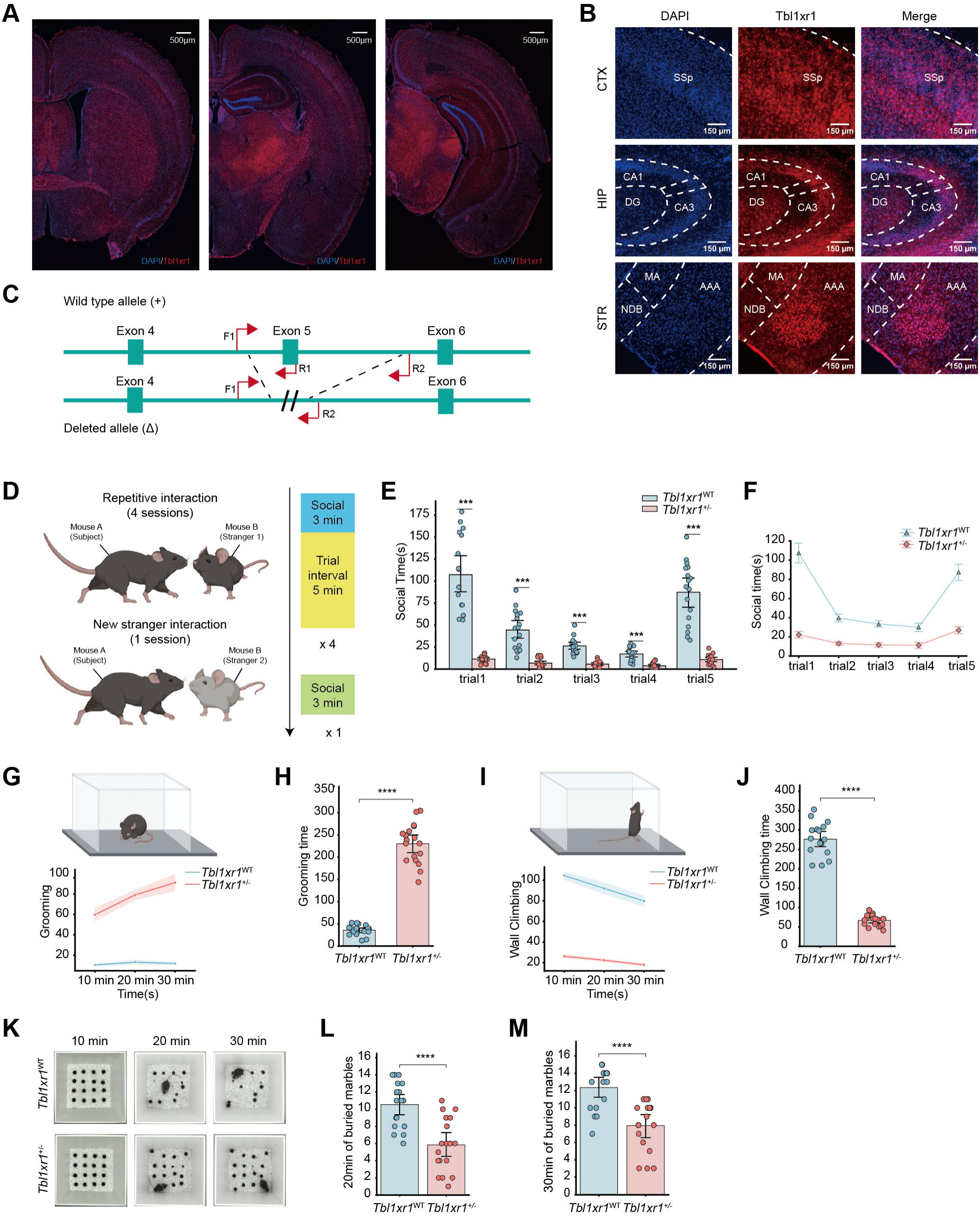
Heterozygous deletion of *Tbl1xr1* exon 5 reduces direct social interaction and increases self-grooming in mice. **(A, B)** Representative coronal sections showing TBL1XR1 immunoreactivity (red) and nuclei counterstained with 4′,6-diamidino-2-phenylindole (DAPI, blue) in the mouse forebrain (A) and at higher magnification (B). Dashed lines mark regional boundaries. Scale bars, 500 µm (A) and 150 µm (B). Images are representative of five mice. CTX, cortex. HIP, hippocampus. STR, striatum and adjacent basal forebrain. SSp, primary somatosensory area. CA1 and CA3, hippocampal fields. DG, dentate gyrus. MA, magnocellular nucleus. NDB, diagonal band nucleus. AAA, anterior amygdalar area. **(C)** Wild-type (+) and mutant (Δ) alleles. Dashed lines indicate the deletion encompassing exon 5. Arrows indicate genotyping primer positions and orientations. **(D–F)** Repeated intruder test. Each mouse encountered the same intruder in trials 1–4 and a new intruder in trial 5. Trials lasted 3 min and were separated by 5 min (D). Interaction time is shown for individual mice and group means by trial (E) and as a time course (F). **(G–J)** Self-grooming (G, H) and wall climbing (I, J) during successive 10-min intervals (G, I) and over the full 30-min session (H, J). **(K–M)** Representative images of the marble-burying test at 10, 20, and 30 min (K) and numbers of marbles buried at 20 min (L) and 30 min (M). Wild-type mice are shown in blue (*n* = 17) and *Tbl1xr1*^+/−^ mice in pink (*n* = 18) in D–M. Dots on bars represent individual mice. Bars and lines show means. Error bars and shading indicate the standard error of the mean (SEM). Brackets in E, H, J, L, and M show genotype comparisons using Tukey’s multiple comparisons test. \*\*\**p* < 0.001, \*\*\*\**p* < 0.0001. See also Figure S1.

Both genotypes preferred a novel object to a familiar one. In the three-chamber test, both preferred a mouse to an empty enclosure and a novel mouse to a familiar one (Figures S1A–S1E). In the repeated intruder test, however, HET mice spent less time interacting directly with a partner than WT mice in all five trials. Mean interaction time declined with repeated encounters and increased when a new partner appeared in both groups (Figures 1D–1F).

HET mice spent more time grooming, spent less time climbing, and buried fewer marbles than WT mice (Figures 1G–1M). Both genotypes preferred the target quadrant in both Barnes maze tests and the closed arms in the elevated plus maze. Open-field activity, center time, and rotarod performance did not differ significantly between genotypes (Figures S1F–S1N). Thus, reduced direct interaction occurred in mice that retained social preference and showed no detectable reduction in locomotion.

### Postnatal gene replacement increases direct interaction and reduces self-grooming

At postnatal day 28 (P28), HET mice received a brain blood barrier (BBB)-crossing adeno-associated virus (AAV-PHP.eB) vector expressing human *TBL1XR1* or enhanced green fluorescent protein (EGFP). WT controls received the EGFP vector (Figures 2A and 2B). Only WT controls showed a significant novel object preference in this cohort. All three groups preferred social stimuli and novel partners in the three-chamber test (Figures S2A, S2B, and S2C–S2E).

**Figure 2.**
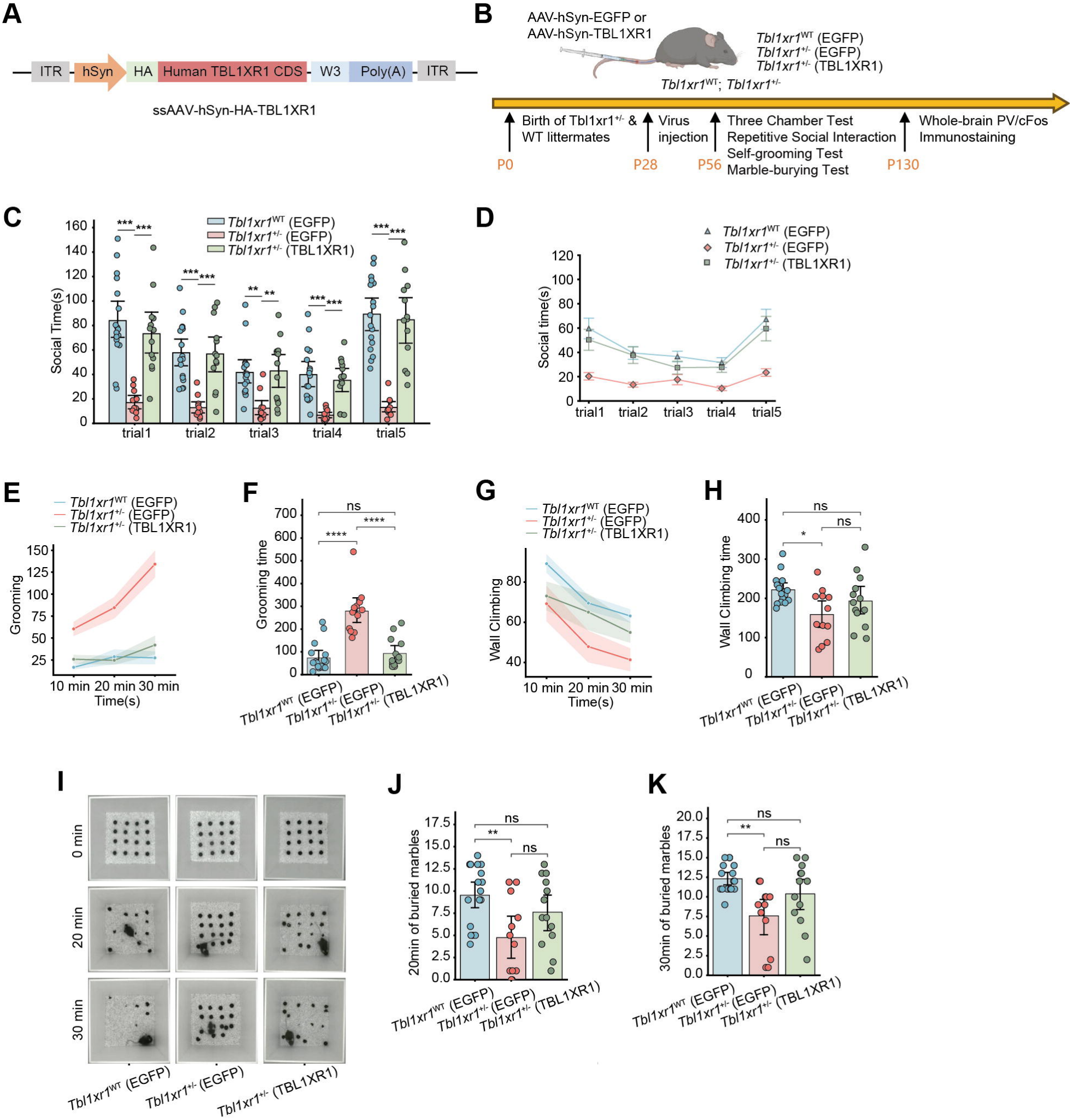
Postnatal *TBL1XR1* gene replacement increases direct social interaction and reduces self-grooming in *Tbl1xr1*^+/−^ mice. **(A)** Single-stranded adeno-associated virus (AAV) vector. The human synapsin promoter (hSyn) drives expression of human TBL1XR1 with an N-terminal hemagglutinin (HA) tag. Inverted terminal repeats (ITRs) flank the cassette, which includes the coding sequence (CDS), W3 element (a shortened form of the woodchuck hepatitis virus posttranscriptional regulatory element), and polyadenylation signal. **(B)** Experimental timeline. Wild-type (WT) mice received the vector expressing enhanced green fluorescent protein (EGFP). *Tbl1xr1*^+/−^ mice received the EGFP or *TBL1XR1* vector. Vectors were administered on postnatal day 28 (P28). Behavioral testing began at P56, and brains were collected at P130 for immunostaining. **(C, D)** Direct interaction time in the repeated intruder test by trial (C) and across trials (D). Mice encountered the same partner in trials 1–4 and a new partner in trial 5. **(E–H)** Self-grooming (E, F) and wall climbing (G, H) during successive 10-min intervals (E, G) and over the full 30-min session (F, H). **(I–K)** Representative images of the marble-burying test at 0, 20, and 30 min (I) and numbers of marbles buried at 20 min (J) and 30 min (K). In C–K, the groups are EGFP-treated WT mice (blue, *n* = 17), EGFP-treated *Tbl1xr1*^+/−^ mice (pink, *n* = 12), and *TBL1XR1*-treated *Tbl1xr1*^+/−^ mice (green, *n* = 13). Dots on bars represent individual mice. Bars and lines show means. Error bars and shading indicate SEM. Groups were compared using Tukey’s multiple comparisons test (C, F, H, J, K). \**p* < 0.05, \*\**p* < 0.01, \*\*\**p* < 0.001, \*\*\*\**p* < 0.0001. ns, not significant. See also Figure S2.

EGFP-treated HET mice interacted less than WT controls in all five intruder trials. *TBL1XR1* treatment increased interaction time in every trial, including the four encounters with the same partner and the final encounter with a new partner (Figures 2C and 2D). Treatment also reduced total grooming time over 30 min. Grooming time in treated mice did not differ significantly from that in WT controls (Figures 2E and 2F).

EGFP-treated HET mice climbed less and buried fewer marbles than WT controls. Treated mice had intermediate values that did not differ significantly from either control group (Figures 2G–2K). All groups preferred the target quadrant in the Barnes maze and the closed arms in the elevated plus maze (Figures S2F–S2H). In the elevated plus maze, mice in all three groups spent significantly more time in the closed arms than in the open arms (Figures S2I and S2J). Rotarod performance did not differ significantly among groups (Figures S2K). The clearest behavioral responses to treatment were increased direct interaction and reduced self-grooming.

### Treatment increases cortical parvalbumin labeling and CUX1 and CTIP2 fluorescence

Of 18 regions examined, five had lower parvalbumin (PV)-positive cell density in EGFP-treated HET mice than in WT controls. These were the primary and secondary motor areas, supplemental somatosensory area, posterior parietal association areas, and visual areas (Figures 3A–3E). Treatment increased density in all five regions and in the primary somatosensory and auditory areas, where the two control groups did not differ significantly. Neither comparison reached significance in the remaining 11 regions.

**Figure 3.**
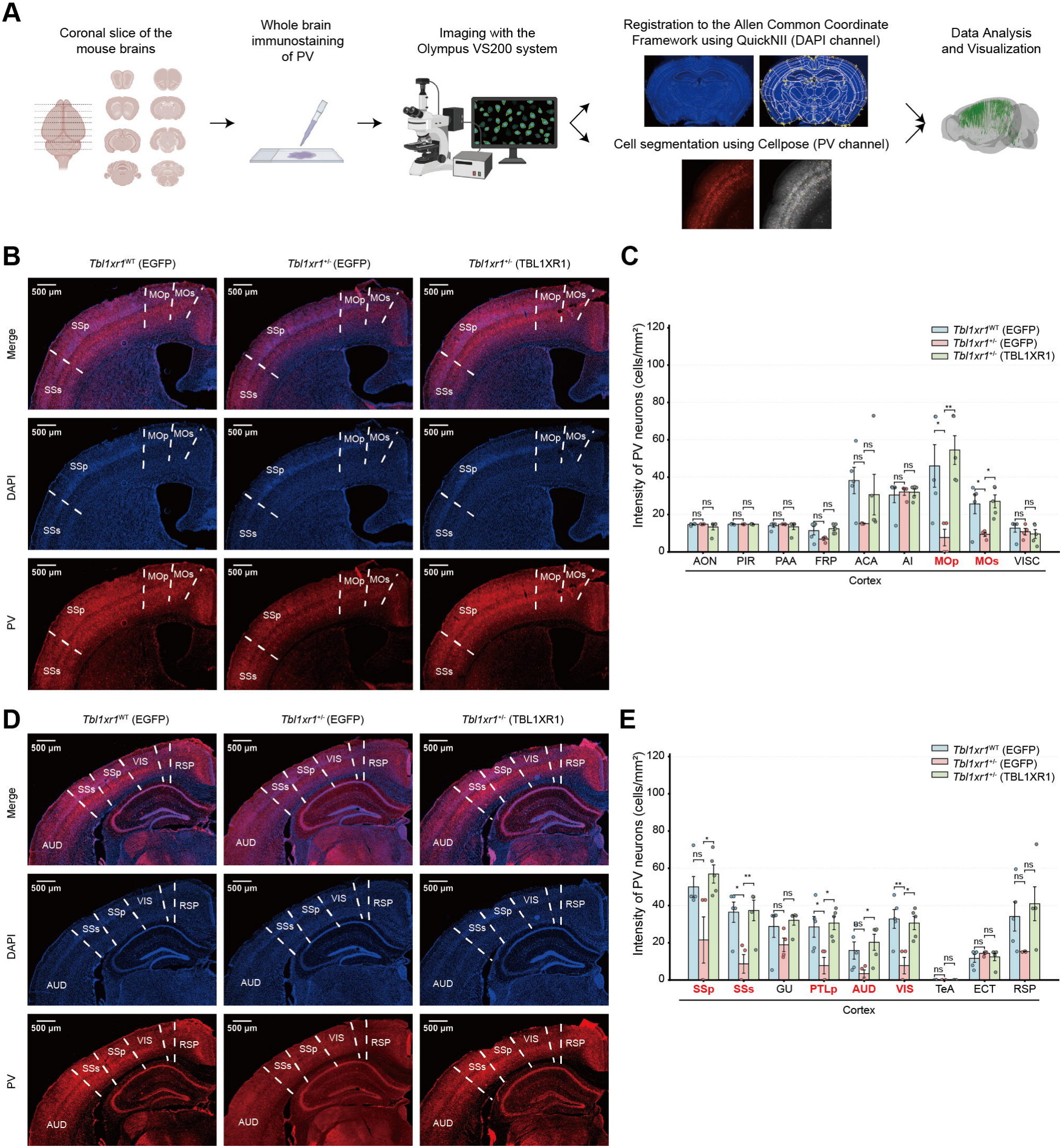
*TBL1XR1* gene replacement increases parvalbumin-positive cell density in seven cortical regions of *Tbl1xr1*^+/−^ mice. **(A)** Brain-wide mapping of parvalbumin (PV) immunoreactivity. Coronal sections were imaged with an Olympus VS200 scanner. The DAPI channel was registered to the Allen Mouse Brain Common Coordinate Framework with QuickNII. Cellpose segmented PV-positive cells for regional density estimates. **(B, C)** Representative sections through motor and somatosensory cortices (B). PV-positive cell density (cells/mm²) in the anterior olfactory nucleus (AON), piriform area (PIR), piriform-amygdalar area (PAA), frontal pole (FRP), anterior cingulate area (ACA), agranular insular area (AI), primary and secondary motor areas (MOp and MOs), and visceral area (VISC) (C). **(D, E)** Representative sections at a more caudal level (D). PV-positive cell density (cells/mm²) in the primary and supplemental somatosensory areas (SSp and SSs), gustatory areas (GU), posterior parietal association areas (PTLp), auditory areas (AUD), visual areas (VIS), temporal association areas (TeA), ectorhinal area (ECT), and retrosplenial area (RSP) (E). In B and D, rows show merged images, DAPI (blue), and PV (red) from top to bottom. Dashed lines indicate regional boundaries. Scale bars, 500 µm. From left to right, columns and groups of bars show EGFP-treated wild-type mice (blue, *n* = 5), EGFP-treated *Tbl1xr1*^+/−^ mice (pink, *n* = 4), and *TBL1XR1*-treated *Tbl1xr1*^+/−^ mice (green, *n* = 5). Red labels indicate regions with a significant difference between the two heterozygous groups. Dots represent individual mice. Bars show means ± SEM. Groups were compared within each region using one-way ANOVA followed by Tukey’s test. \**p* < 0.05, \*\**p* < 0.01. ns, not significant.

After normalization to 4′,6-diamidino-2-phenylindole (DAPI) fluorescence, CUX1 fluorescence in layers II–III and CTIP2 fluorescence in layer V were lower in EGFP-treated HET mice than in WT controls. Both measures increased with treatment and no longer differed significantly from WT values. TBR1 fluorescence in layer VI did not differ significantly among groups (Figures 4A–4F). Thus, treatment affected PV labeling in seven regions and two of the three cortical layer markers.

**Figure 4.**
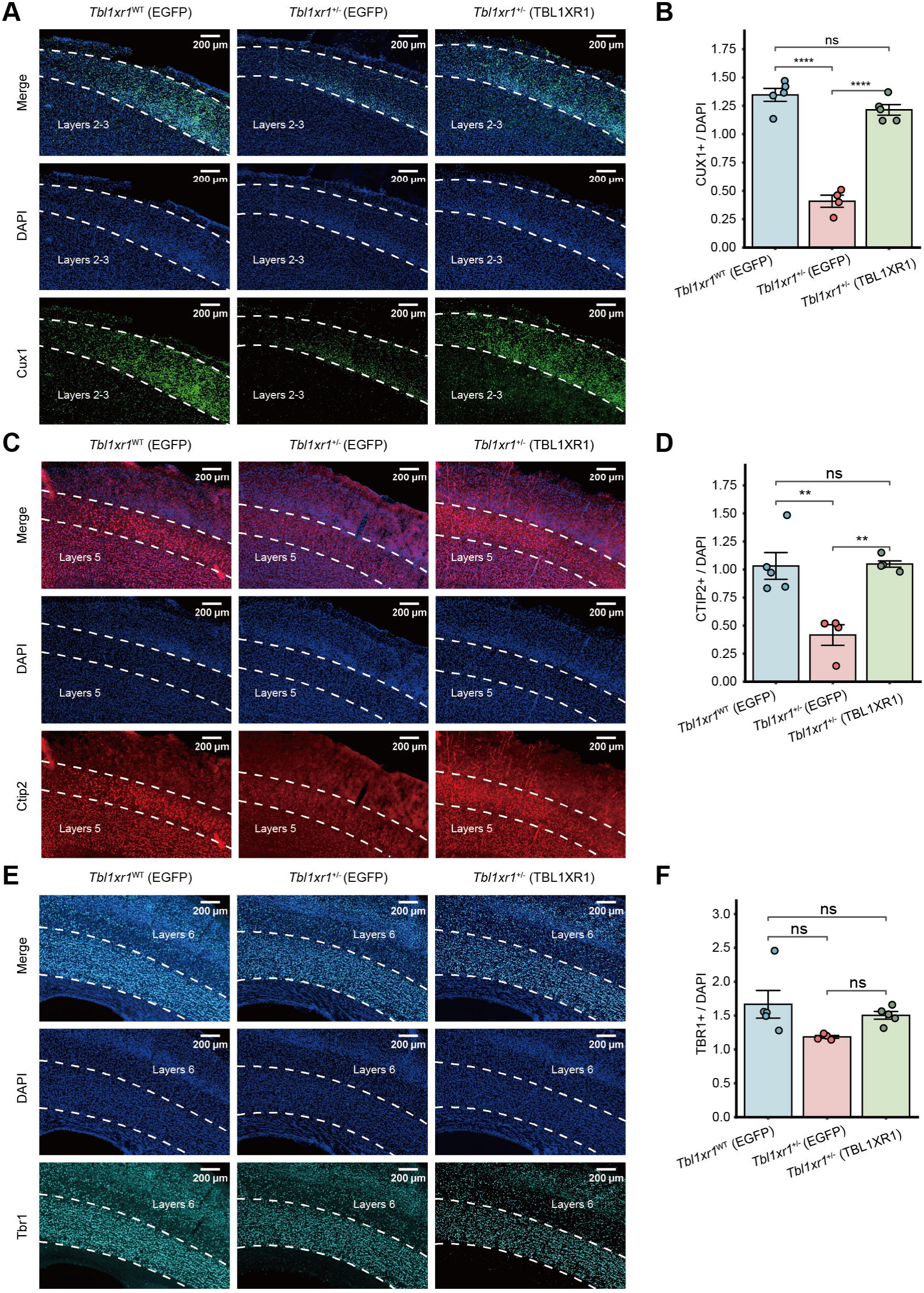
Cortical layer markers after *TBL1XR1* gene replacement in *Tbl1xr1*^+/−^ mice. **(A, B)** CUX1 immunofluorescence (green) in layers II–III (A) and the corresponding CUX1/DAPI fluorescence intensity ratio (B). **(C, D)** CTIP2 immunofluorescence (red) in layer V (C) and the CTIP2/DAPI intensity ratio (D). **(E, F)** TBR1 immunofluorescence (cyan) in layer VI (E) and the TBR1/DAPI intensity ratio (F). In A, C, and E, rows show merged images, DAPI nuclear staining (blue), and the indicated marker alone from top to bottom. Dashed lines delineate the cortical layers analyzed. Scale bars, 200 µm. In B, D, and F, the fluorescence intensity of each marker was divided by the DAPI fluorescence intensity in the same layer. From left to right, columns and bars show EGFP-treated wild-type mice (blue, *n* = 5), EGFP-treated *Tbl1xr1*^+/−^ mice (pink, *n* = 4), and *TBL1XR1*-treated *Tbl1xr1*^+/−^ mice (green, *n* = 5) for all three markers. Dots represent individual mice. Bars show means ± SEM. Groups were compared separately for each marker using one-way ANOVA followed by Tukey’s test. \*\**p* < 0.01, \*\*\*\**p* < 0.0001. ns, not significant.

### Gene replacement partially restores sleep during the light phase

Sleep and wake time did not differ significantly among groups during the dark phase (Figures 5A–5C). During the light phase, EGFP-treated HET mice spent nearly twice as much time awake as WT controls and less time in both non–rapid eye movement (NREM) and rapid eye movement (REM) sleep (all *p* ≤ 10^−5^).

**Figure 5.**
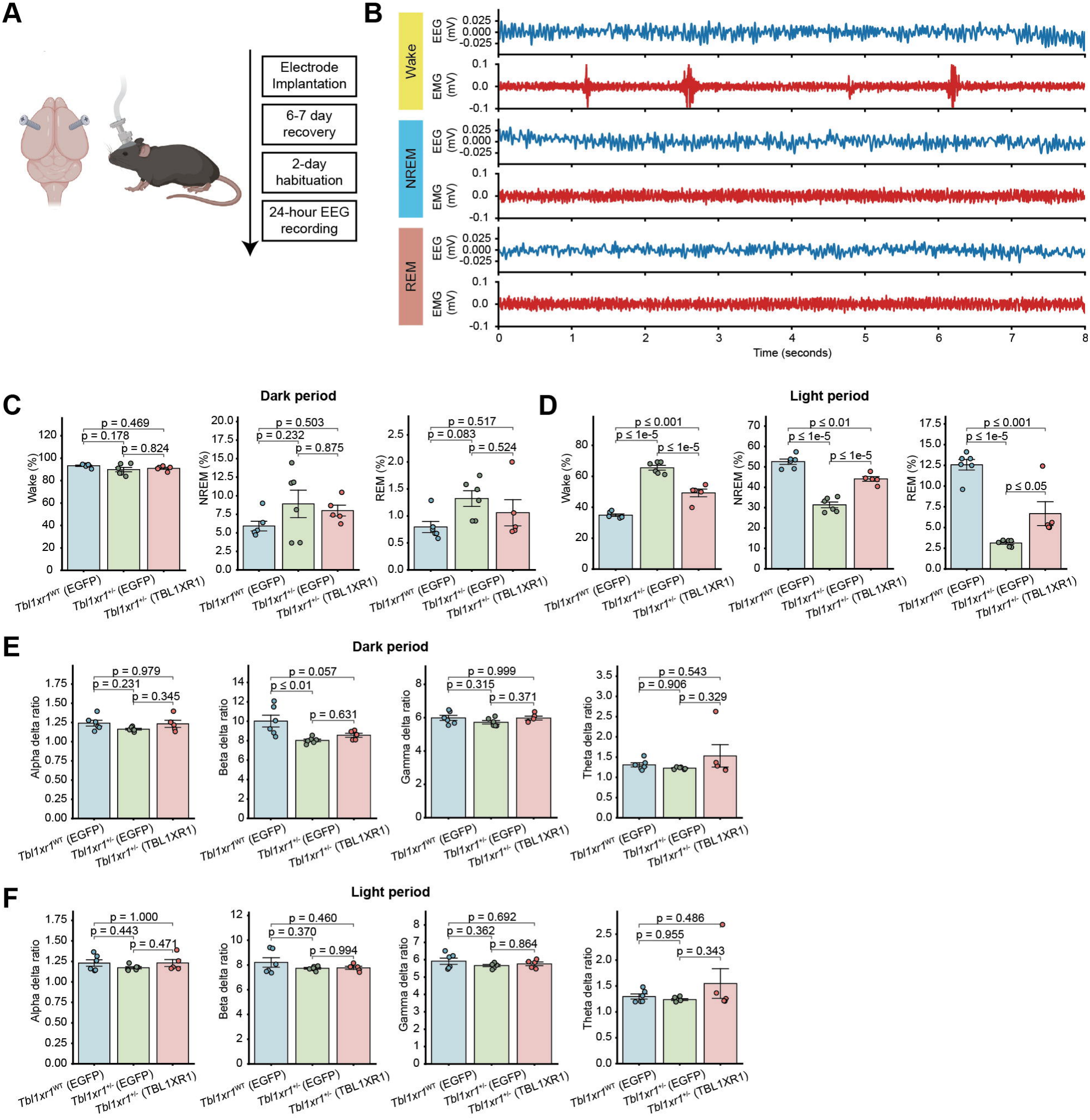
*TBL1XR1* gene replacement reduces wakefulness and increases light-phase NREM and REM sleep in *Tbl1xr1*^+/−^ mice. **(A)** Electrode placement and recording schedule. After postoperative recovery and 2 days of habituation, electroencephalography (EEG) and electromyography (EMG) were recorded simultaneously for 24 h. **(B)** Representative 8-s EEG (blue) and EMG (red) traces during wakefulness (top), non–rapid eye movement (NREM) sleep (middle), and rapid eye movement (REM) sleep (bottom). Amplitudes are shown in millivolts. **(C, D)** Percentage of valid recording time spent awake, in NREM sleep, and in REM sleep during the dark (C) and light (D) phases. Percentages were calculated separately for each phase. **(E, F)** EEG band ratios during the dark (E) and light (F) phases. From left to right, the graphs show alpha/delta (α/δ), beta/delta (β/δ), gamma/delta (γ/δ), and theta/delta (θ/δ). In C–F, bars from left to right show EGFP-treated wild-type mice (blue, *n* = 6), EGFP-treated *Tbl1xr1*^+/−^ mice (green, *n* = 6), and *TBL1XR1*-treated *Tbl1xr1*^+/−^ mice (pink, *n* = 5). Dots represent individual mice. Bars show means ± SEM. Groups were compared for each measure within each phase using one-way ANOVA followed by Tukey’s test. Brackets show pairwise *p* values. See also Figure S3.

Compared with EGFP-treated HET mice, treated HET mice spent less of the light phase awake (approximately 49% vs. 66%, *p* ≤ 10^−5^) and more in NREM sleep (44% vs. 31%, *p* ≤ 10^−5^) and REM sleep (7% vs. 3%, *p* ≤ 0.05). All three measures still differed significantly from WT values (Figure 5D).

The dark-phase beta-to-delta (β/δ) power ratio was lower in EGFP-treated HET mice than in WT controls (*p* ≤ 0.01). Treatment did not significantly alter this ratio (*p* = 0.631) or any other ratio in either phase (Figures 5E and 5F). During the dark phase, EGFP-treated HET mice had lower mean absolute β amplitudes in NREM and REM sleep and higher σ amplitudes in REM sleep than WT controls. During the light phase, σ amplitudes were higher across all three states. Treated HET mice had higher α and lower β amplitudes during REM sleep in both phases than WT controls. Treatment did not significantly affect mean absolute amplitude in any of the 36 combinations of band, state, and phase (Figure S3). Thus, treatment partially restored the time spent in both sleep stages during the light phase.

### Waking EEG responses vary with behavioral state

During quiet wakefulness, EGFP-treated HET mice had higher absolute γ, β, and σ power and higher relative γ and β power than WT controls. Treatment reduced absolute and relative γ and β power (Figures 6A and 6B) and increased relative α, θ, and δ power. Absolute power in the latter three bands did not differ significantly among groups (Figure S4A).

**Figure 6.**
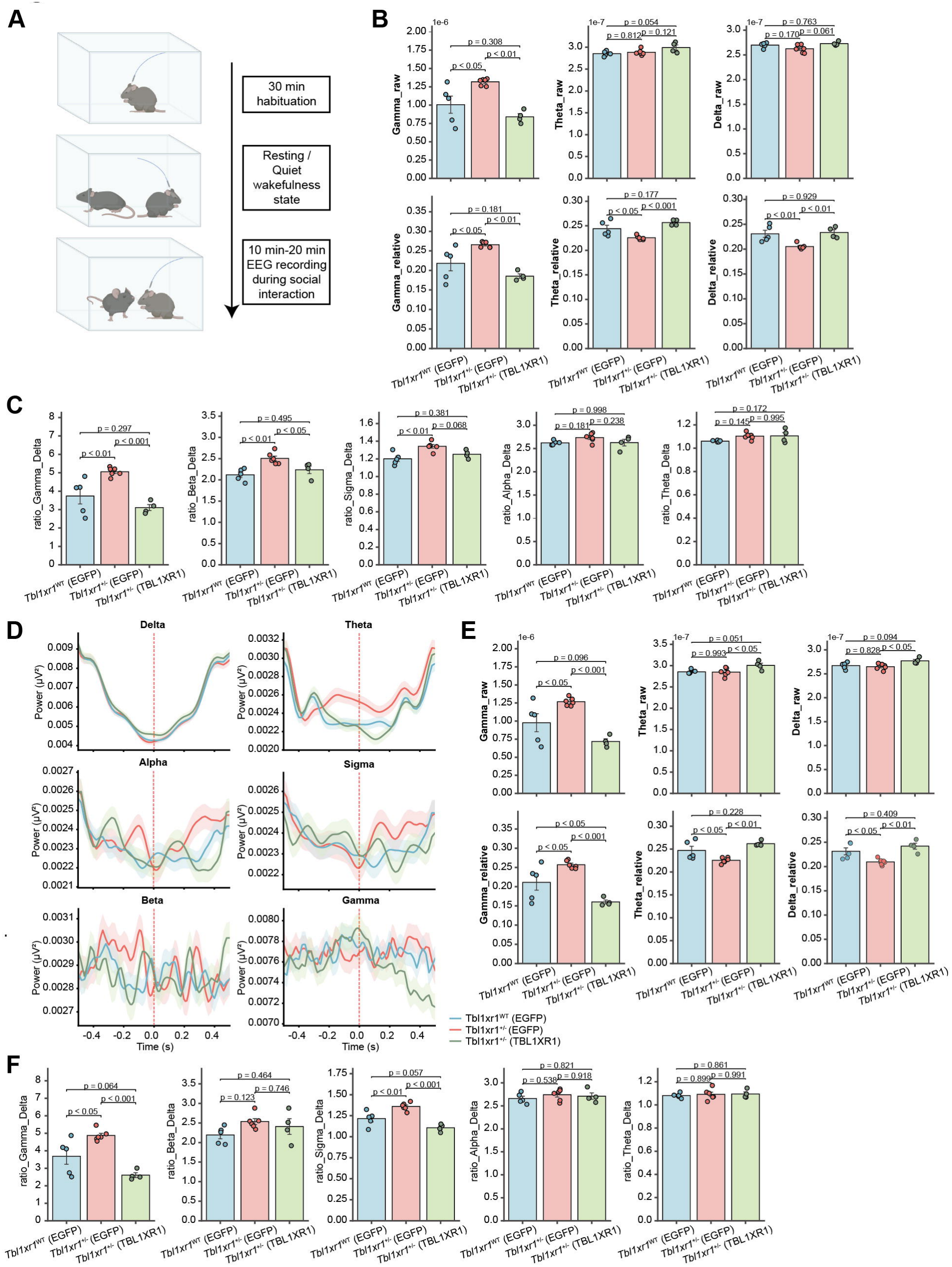
EEG power and band ratios during quiet wakefulness and social interaction after *TBL1XR1* gene replacement. **(A)** Recording paradigm. After 30 min of habituation, electroencephalographic (EEG) activity was assessed during quiet wakefulness and social interaction with a conspecific. **(B, C)** Absolute (top) and relative (bottom) power in the gamma (γ), beta (β), and sigma (σ) bands during quiet wakefulness (B). Ratios of γ, β, σ, alpha (α), and theta (θ) power to delta (δ) power, from left to right (C). **(D)** EEG power (µV²) in six bands from 0.5 s before to 0.5 s after social interaction onset. The vertical dashed red line marks interaction onset (*t* = 0 s). Lines show means and shading indicates SEM. **(E, F)** Absolute and relative power (E) and band-to-δ power ratios (F) during social interaction, in the same order as in B and C. In B and E, absolute power is expressed in µV² and relative power is the fraction of total power from 1 to 45 Hz. The groups were EGFP-treated wild-type mice (*n* = 5), EGFP-treated *Tbl1xr1*^+/−^ mice (*n* = 6), and *TBL1XR1*-treated *Tbl1xr1*^+/−^ mice (*n* = 4) in both states. In B, C, E, and F, bars appear in this order from left to right (pink, blue, green). In D, the corresponding traces are blue, red, and green. Dots represent individual mice. Bars show means ± SEM. Groups were compared within each state and measure using one-way ANOVA followed by Tukey’s test. Brackets show pairwise *p* values. See also Figures S4 and S5.

All five band-to-δ power ratios were lower in EGFP-treated HET mice than in WT controls. Treatment increased β/δ, σ/δ, α/δ, and θ/δ, although all four remained below WT levels. The treatment effect on γ/δ was nonsignificant (*p* = 0.126, Figure 6C).

Across groups, δ power reached a minimum near the onset of social interaction (Figure 6D). During interaction, EGFP-treated HET mice again had higher absolute γ, β, and σ power and higher relative γ and β power than WT controls. Treatment reduced absolute power in all three bands and relative γ power (Figure 6E). Relative θ and δ power increased, whereas relative α and absolute θ power did not differ significantly between HET groups (Figure S4B). The same four ratios that responded at rest increased during social interaction and did not differ significantly from WT values after treatment. Again, γ/δ showed no significant treatment effect (*p* = 0.258, Figure 6F).

During self-grooming, absolute γ, β, and σ power and relative γ and β power were higher in EGFP-treated HET mice than in WT controls. The treatment effects on absolute and relative γ power did not reach significance (*p* = 0.066 and 0.068, respectively). All five ratios remained below WT values in both HET groups. Only relative δ power differed significantly between the two HET groups, increasing with treatment but remaining below WT levels (Figures S5A–S5E). Thus, γ power and four band ratios responded to treatment during rest and social interaction despite little change during grooming.

## Discussion

AAV-mediated *TBL1XR1* gene replacement at P28 increased direct social interaction, reduced excessive self-grooming, and partially restored light-phase sleep in HET mice. Treatment also increased cortical PV labeling and reduced excess γ power during quiet wakefulness and social interaction.

Although TBL1XR1 regulates neural progenitor proliferation and differentiation,^9^ social behavior and sleep remained modifiable beyond the neonatal period. In mouse models of Pitt–Hopkins and Angelman syndromes, the therapeutic window varies by phenotype.^10,12^ We began behavioral testing on postnatal day 56 (P56) and therefore cannot distinguish reversal of deficits present at P28 from effects on their subsequent development.

Mice lacking detectable brain TBL1XR1 show deficits in both three-chamber social approach and direct interaction.^9^ HET mice retained three-chamber social preference yet spent less time interacting directly with another mouse. Treatment increased interaction across four encounters with the same partner and a fifth with a new partner. The benefit thus extended beyond the initial response to novelty. Neither climbing nor marble burying changed significantly with treatment. PV-positive cell density increased in seven cortical regions after treatment, including all five with a deficit in HET controls. Given the role of TBL1XR1 in transcriptional regulation,^4,5^ more interneurons may have expressed enough PV to be detected. In *Shank1* and *Shank3* mutants, lower PV expression accounted for fewer PV-positive cells despite stable interneuron counts with an independent marker.^13^ Likewise, DAPI-normalized CUX1 and CTIP2 fluorescence cannot be equated with the cell counts reported in mice lacking detectable brain TBL1XR1.^9^

The increase in cortical PV labeling coincided with lower waking γ power. Impaired NMDA receptor signaling in PV interneurons can increase baseline γ power despite reduced spike synchrony.^14,15^ Elevated γ power also accompanies reduced interhemispheric γ coherence in *Csnk2b*^+/−^ mice.^11^ The higher frequency of spontaneous excitatory currents in *Tbl1xr1*-deficient cortex also implicates altered excitatory drive.^9^ We did not measure synchrony or establish a causal link between PV labeling and functional improvement.

Sleep provided a functional outcome independent of task performance. Treatment reduced light-phase wakefulness by approximately 17 percentage points, closing about half the gap between HET and WT controls. Time spent in both NREM and REM sleep increased but remained below WT levels.

Female *Mecp2*^R255X/X^ mice also show excess light-phase wakefulness and reduced REM sleep.^16^ Although MeCP2 binds TBLR1,^4^ similar sleep phenotypes can arise through other pathways. Postnatal *Ube3a* reactivation improved REM sleep in a mouse model of Angelman syndrome.^17^ In a survey of families affected by *TBL1XR1*-related disorders, 20 of 41 caregivers cited sleep disturbance as a reason for genetic testing.^3^ Polysomnography could clarify which sleep stages are affected in children and whether sleep continuity is impaired.

Treatment reduced absolute and relative γ power at rest and during social interaction. Four band-to-δ ratios increased in both states, whereas γ/δ did not change significantly. Changes in relative δ power and the contribution of aperiodic activity complicate interpretation of these ratios.^18^ Treated mice groomed less, yet neither γ power nor any ratio changed significantly during grooming. A change in time spent grooming can shift the spectrum averaged over a session even if the EEG during grooming is unchanged.

Baclofen reduced resting γ power in both a mouse model of fragile X syndrome and people with the disorder.^19^ In children with Angelman syndrome, rugonersen produced a dose-dependent reduction in excess δ power, an exploratory outcome.^20^ Clinical EEG findings in children with *TBL1XR1* variants vary,^21^ and it remains unclear whether resting γ power is consistently elevated. Human studies should assess test–retest reliability and account for age, medication, vigilance, and muscle activity that can contaminate scalp γ recordings.^22^

Our studies of *TBL1XR1*, *MEF2C*, and *TBR1* haploinsufficiency used a common framework to assess postnatal AAV gene replacement.^23,24^ Each combined social behavior assays with regional PV mapping and EEG recordings during defined behavioral states. In all three models, treatment improved selected social behaviors and increased PV labeling in specific brain regions.

The EEG measures that responded to treatment varied by model. In *Mef2c* mutant mice, the brain-enriched MEF2C isoform altered selected band ratios across sleep–wake states. The increase in PV labeling reached significance only in the secondary motor area.^23^ *TBR1* replacement improved θ suppression and γ enhancement during social interaction without significantly changing sleep–wake proportions.^24^ In *Tbl1xr1*^+/−^ mice, treatment reduced excess γ power even at rest. Comparing resting and task-related EEG can therefore help identify the recording state and spectral measure most sensitive to treatment in each model.

The rationale for supplementation is strongest for *TBL1XR1* haploinsufficiency.^1,7,8^ Whether additional WT protein compensates for missense variants that disrupt specific interactions remains uncertain.^4–6^ Further studies should define the therapeutic window, assess durability and tolerability, and determine how much neuronal transduction is needed for benefit.

Resting γ power merits evaluation as a candidate pharmacodynamic biomarker in *TBL1XR1* haploinsufficiency, particularly for children who have difficulty completing social tasks. The small EEG cohorts and multiple comparisons warrant independent replication with prespecified outcomes. Longitudinal studies should establish whether changes in resting γ power within individuals track improvements in sleep or social engagement.

## Materials and methods

### Animals and study design

We generated mice with a heterozygous deletion of *Tbl1xr1* exon 5 (*Tbl1xr1*^+/−^, HET) on a C57BL/6 background and compared them with wild-type (WT) littermates. Mice of both sexes were maintained on a 12-h light/12-h dark cycle with free access to food and water. The Institutional Animal Care and Use Committee of Songjiang Hospital Affiliated to Shanghai Jiao Tong University School of Medicine approved the study (ACE-004-2025).

In the treatment cohort, HET mice received an adeno-associated virus (AAV) vector expressing hemagglutinin-tagged human TBL1XR1 or a control vector expressing enhanced green fluorescent protein (EGFP). WT littermates received the control vector. Both vectors used the human synapsin promoter and the AAV-PHP.eB capsid. At postnatal day 28 (P28), each mouse received 1 × 10^13^ vector genomes intravenously. Group allocation took sex and litter into account.

### Behavioral assessment

Behavioral testing began at P56 in the treatment cohort. We assessed object recognition, social preference, direct interaction, self-grooming, wall climbing, marble burying, spatial memory, anxiety-related behavior, and motor performance. In the repeated intruder test, each mouse encountered the same partner in four 3-min trials and a novel partner in the fifth trial. Observers blinded to genotype and treatment scored active social investigation. Individual assays are described in the supplemental methods.

### Immunofluorescence

On postnatal day 130 (P130), we mapped parvalbumin (PV) immunoreactivity in serial coronal sections. We registered images to the Allen Mouse Brain Common Coordinate Framework, segmented PV-positive cells with Cellpose, and calculated cell density for each mouse and region. We divided the fluorescence intensity of CUX1, CTIP2, or TBR1 by that of the nuclear counterstain DAPI in the corresponding cortical layer.

### Sleep and waking EEG

We implanted electrodes on postnatal day 90 (P90), recorded EEG and electromyography (EMG) for 24 h starting at lights on, and scored wakefulness, non–rapid eye movement (NREM) sleep, and rapid eye movement (REM) sleep in 4-s epochs. We calculated the percentage of valid recording time in each state separately for the light and dark phases.

Synchronized video and EEG allowed us to distinguish quiet wakefulness, social interaction, and self-grooming. For each of six bands, we measured absolute power and power relative to total power at 1–45 Hz. We divided the power in each of the other five bands by delta power. We averaged measurements over each grooming bout from onset to cessation. Recording and analysis details are provided in the supplemental methods.

### Statistical analysis

The mouse was the biological replicate. We report means ± standard errors of the mean (SEM). For individual continuous measures across three groups, we used one-way analysis of variance (ANOVA) followed by Tukey’s multiple comparisons test. For the three-chamber assay, we modeled group and stimulus, with stimulus as the within-mouse factor. We used two-sided tests and a significance threshold of 0.05 after adjustment for multiple comparisons. Group sizes are given in the figure legends.

## Data availability

All data supporting the findings of this study are included in the article and its supplemental information. The algorithms and analysis scripts used for EEG data processing, statistical analysis, and social behavior quantification are available from the corresponding author upon reasonable request.

## Acknowledgments

We thank the families affected by *TBL1XR1*-related disorders for their participation and support. This work was supported by the National Science and Technology Major Project (2025ZD0214700), the National Natural Science Foundation of China (82430046 [ZQ] and 3260070098 [JZL]), and the Project of Medical Technology Research and Transformation supported by the Shanghai Municipal Health Commission (2024ZZ1007).

## Author contributions

C.Y. and Z.Q. conceived and designed the study. C.Y., Z.J., T.L., and G.T. performed the behavioral tests, EEG recordings, and immunohistochemical experiments. Y.Y. and Z.J. conducted the viral injections. C.Y., Z.J., T.L., and S.W. analyzed the behavioral, EEG, and immunohistochemical data. C.Y., Z.J., and T.L. assisted with atlas registration for PV neuron quantification. Y.Y. and Y.Z. were responsible for mouse breeding and genotyping. Z.Q. wrote the manuscript.

## Supplemental information

Supplemental information includes supplemental methods and Figures S1–S5.

## Declaration of generative AI and AI-assisted technologies in the writing process

During the preparation of this manuscript, the authors used ChatGPT (OpenAI) to assist with literature synthesis, drafting, organization, language editing, and formatting. The authors reviewed and edited the text, verified the scientific content, analyses, interpretations, and references, and take full responsibility for the published work.

