## Supplemental figures for "Postnatal *TBL1XR1* gene replacement improves social interaction and sleep in mice and reveals a candidate EEG biomarker"


#### Supplementary Methods

##### Animals, housing, and genotyping

Mice were maintained on a C57BL/6 background under specific-pathogen-free conditions with food and water available ad libitum. Lights were on from 07:00 to 19:00. Both male and female mice were studied, and group allocation took sex and litter into account. All procedures followed institutional guidelines and were approved by the Institutional Animal Care and Use Committee of Songjiang Hospital Affiliated to Shanghai Jiao Tong University School of Medicine, Shanghai, China (ACE-004-2025).

##### Generation and genotyping of heterozygous *Tbl1xr1* knockout mice

We used a constitutive *Tbl1xr1* knockout line generated on the C57BL/6JCya background (C57BL/6JCya-$Tbl1xr1^{em1}$/Cya, Cyagen). The deletion encompasses exon 5 and portions of the flanking introns. The targeting map shows guide RNA sites in intron 4 (gRNA-A1 and gRNA-B1) and intron 5 (gRNA-A2 and gRNA-B2). We compared heterozygous mice ($Tbl1xr1^{+/-}$, HET) with wild-type (WT) littermates.

The genotyping protocol specifies two separate PCR assays using genomic DNA from tail biopsies. Both assays share the forward primer F1 (5′-TTACCACATTGCCACAGTTAGCAT-3′). The deletion-spanning assay pairs F1 with R1 (5′-ACCTCAGCATGGCTGAATTAAACA-3′), whereas the WT-specific assay pairs F1 with R2 (5′-CGACCATCAAATAAGGTGCCATC-3′).

Each 25-μL reaction contains 12.5 μL of 2× Taq Master Mix (Dye Plus, Vazyme, P222-C2), 1 μL of each primer (10 μM), 1.5 μL of genomic DNA, and 9 μL of water. The cycling program consists of initial denaturation at 94°C for 3 min, 35 cycles of 94°C for 30 s, 60°C for 35 s, and 72°C for 35 s, and a final extension at 72°C for 5 min.

Agarose gel electrophoresis distinguishes heterozygotes by the presence of both the 298-bp deletion-specific product (F1/R1) and the 521-bp WT-specific product (F1/R2). WT mice yield the 521-bp product without the 298-bp product. Genotype assignment does not depend on the 1,499-bp WT product of the F1/R1 reaction, which may fail to amplify.

#### AAV vectors and administration

The human *TBL1XR1* coding sequence was based on the reference transcript NM_024665.7 (ENST00000457928.7). The expression cassette included the human synapsin (hSyn) promoter, an N-terminal hemagglutinin tag, the *TBL1XR1* coding sequence, a woodchuck hepatitis virus posttranscriptional regulatory element, and a polyadenylation signal, flanked by AAV2 inverted terminal repeats. The control vector expressed enhanced green fluorescent protein (EGFP) under the same promoter. PackGene packaged both constructs in AAV-PHP.eB capsids.

On postnatal day 28 (P28), $Tbl1xr1^{+/-}$ mice received the *TBL1XR1* or EGFP vector and WT littermates received the EGFP vector. Each mouse received $1 \times 10^{13}$ vector genomes in 100 μL by lateral tail vein injection. Mice were monitored for 1 h before being returned to their home cages.

#### Behavioral testing

Testing of vector-treated mice began at P56. Behavioral tests took place during the light phase. Mice were handled for 3 consecutive days before testing and acclimated to the room for at least 30 min before each session. Assays were separated by 24–48 h. Apparatuses and stimulus enclosures were cleaned between animals. Sessions were video-recorded. Investigators assessing behavior and analyzing data were blinded to genotype and treatment. Automated tracking used custom Python scripts. Observers scored direct social interaction and self-grooming with custom MATLAB software.

##### Novel object recognition

Mice explored two identical purple triangular prisms placed in opposite corners of a 40 × 40 × 40 cm arena for 10 min. For the 10-min recognition trial, one prism was replaced by a green cylinder. We compared the time spent exploring the familiar and novel objects.

##### Three-chamber test

Mice explored the apparatus for 10 min on the preceding day and again immediately before testing. In the 10-min social approach phase, the subject chose between a wire enclosure containing an unfamiliar, sex-matched mouse and an empty enclosure. In the 10-min social novelty phase, a second unfamiliar mouse occupied the previously empty enclosure. The first mouse remained in place. Stimulus mice were habituated to the enclosures for at least 1 h. Stimulus positions were counterbalanced. Interaction time included orientation toward or investigation of an enclosure within 3.5 cm.

#### Repeated intruder test

In the subject’s home cage, the subject interacted freely with the same initially unfamiliar mouse during four 3-min trials separated by 5-min intervals. A new unfamiliar mouse was introduced for the fifth 3-min trial. A blinded observer scored the duration of active social investigation, including sniffing and close investigation.

#### Self-grooming, wall climbing, and marble burying

Each mouse explored a 24 × 24 cm chamber for 30 min. Self-grooming and wall climbing were quantified in successive 10-min intervals and over the full session. For marble burying, a 24 × 24 cm chamber was filled to approximately one-third of its height with bedding. Sixteen black glass beads were placed on the surface in a 4 × 4 grid. Video recordings were reviewed at 20 and 30 min. Displaced and buried beads were recorded separately. The figures report buried beads.

#### Barnes maze

The white circular platform measured 100 cm in diameter and stood 80 cm above the floor. Twenty holes, each 5 cm in diameter, were spaced evenly around its perimeter. A dark escape box served as the target. Two standing lamps and an overhead lamp provided approximately 3,000 lux. The platform and escape box were cleaned between trials, and the platform was rotated to reduce olfactory cues. Habituation was followed by 4 days of training. Spatial memory was assessed on day 6 by comparing time spent in the target and opposite quadrants.

#### Open field and elevated plus maze

Mice explored a 40 × 40 cm open field for 30 min under 50 lux. The center measured 20 × 20 cm. We assessed immobility time, time in the center, total distance traveled, and mean velocity.

The elevated plus maze had two open and two enclosed arms, each 30 cm long and 5 cm wide. Mice acclimated to the room for 1 h and were placed at the intersection facing an enclosed arm. We measured time in open and enclosed arms over 10 min.

##### Rotarod

On days 1 and 2, mice completed two training trials per day, with the rod accelerating from 4 to 40 rpm over 300 s. On day 3, mice completed two test trials at 8–80 rpm. Trials were separated by 30 min. We recorded distance traveled and latency to fall.

#### Tissue preparation and immunofluorescence

At P130, mice were deeply anesthetized with isoflurane and transcardially perfused with ice-cold phosphate-buffered saline followed by 4% paraformaldehyde. Brains were postfixed overnight at 4 °C in 4% paraformaldehyde. Coronal sections (40 µm) were collected with a Leica cryostat from +2.58 to −5.68 mm relative to bregma.

Free-floating sections were blocked for 1 h at room temperature in 5% donkey serum and 0.1% Triton X-100. Sections were incubated overnight at 4 °C with rabbit monoclonal anti-parvalbumin (PV) antibody (Abcam, ab181086), Tbl1xr1 antibody (Abcam ab117761)，Cux1 antibody (Abcam, ab307821)，Ctip2 antibody (Abcam ab18465)，Tbr1 antibody (Abcam ab183032), and then washed and incubated for 2 h at room temperature with a fluorescent donkey anti-rabbit secondary antibody (Thermo Fisher Scientific, A-31572, 1:1,000). Nuclei were counterstained with DAPI. Staining batches included sections from different groups. Reagents and imaging settings were held constant within each batch.

##### Regional PV-positive cell density and cortical marker fluorescence

Sections were scanned on an Olympus VS200 system with a 10× objective. DAPI images were registered to the Allen Mouse Brain Common Coordinate Framework, version 3, using QuickNII. PV-immunoreactive profiles were segmented with Cellpose and assigned to atlas regions. PV-positive cell density was calculated for each region as the number of segmented profiles divided by the analyzed area in $mm^2$. Regional measurements were summarized within each mouse. Segmentation, registration checks, and regional extraction were performed blinded to group assignment.

For cortical layer analyses, the fluorescence intensity of each marker was divided by DAPI fluorescence intensity in the same layer. We quantified CUX1 in layers II–III, CTIP2 in layer V, and TBR1 in layer VI.

#### Electrophysiology

##### Electrode placement and sleep recordings

At P90, mice were anesthetized with isoflurane and placed in a stereotaxic frame. Bilateral recording screws were positioned over the dorsal hippocampus (anteroposterior −2.06 mm and mediolateral ±1.80 mm relative to bregma). Ground and reference electrodes were placed over the cerebellum, and electromyography (EMG) leads were inserted into the left and right nuchal muscles. Dental cement secured the assembly.

After recovery, mice were habituated to the tether and recording chamber for 2 days. Continuous EEG and EMG were acquired for 24 h starting at lights on (zeitgeber time 0) using a Medusa Small Animal Electrophysiology Recording System (Bio-Signal Technologies). Signals were sampled at 250 Hz with a 50-Hz line-noise filter.

#### Vigilance states and spectral measures

IntelliSleepScorer v1.2 classified 4-s epochs as wakefulness, non–rapid eye movement (NREM) sleep, or rapid eye movement (REM) sleep. Low-amplitude mixed-frequency EEG with variable or sustained EMG activity indicated wakefulness. Slow waves with reduced EMG tone characterized NREM sleep. Theta-dominant activity with minimal nuchal EMG characterized REM sleep. A blinded investigator reviewed the classifications. We calculated the percentage of valid time in each state separately for each 12-h phase.

We estimated power spectral density using Welch’s method with a 256-point window, a 128-point overlap, and a 256-point fast Fourier transform. We analyzed six frequency bands, namely $\delta$ (1–4 Hz), $\theta$ (4–8 Hz), $\alpha$ (8–12 Hz), $\sigma$ (12–15 Hz), $\beta$ (15–30 Hz), and $\gamma$ (30–45 Hz). For Supplementary Fig. S3, mean absolute amplitude was calculated by averaging absolute values of the bandpass-filtered signal within each vigilance state and phase.

#### Quiet wakefulness, social interaction, and self-grooming

EEG and video were synchronized. After 30 min of habituation, recordings included quiet wakefulness and encounters with a conspecific. A blinded observer annotated face-to-face and anogenital sniffing with custom MATLAB software. Social interaction bouts shorter than 3 s were excluded, and bouts separated by less than 10 s were merged. The onset of social interaction defined time zero in Fig. 6D.

Self-grooming was annotated independently during a 30-min session that began when the conspecific entered the cage. Each EEG measure was averaged over the entire grooming bout, from the start of grooming to its cessation. The 1-s traces in Supplementary Fig. S5B illustrate the time course of power around the alignment point.

For waking EEG, relative power was calculated as band power divided by total power from 1 to 45 Hz. For each band-to-$\delta$ ratio, power in the indicated band was divided by $\delta$ power. Social interaction measurements were averaged across bouts within each mouse before group comparisons.

#### Statistical analysis

We used the Python packages statsmodels for statistical analysis and statannotations for figure annotations. The individual mouse was the biological replicate. For continuous outcomes across three groups, we used one-way ANOVA followed by Tukey’s multiple comparisons test. Three-chamber analyses included group and stimulus, with stimulus treated as a repeated measure within each mouse. Data are presented as means ± SEM. Tests were two-sided, and adjusted *P* values below 0.05 were considered significant.

### Supplementary Figure S1

#### Supplementary Figure 1

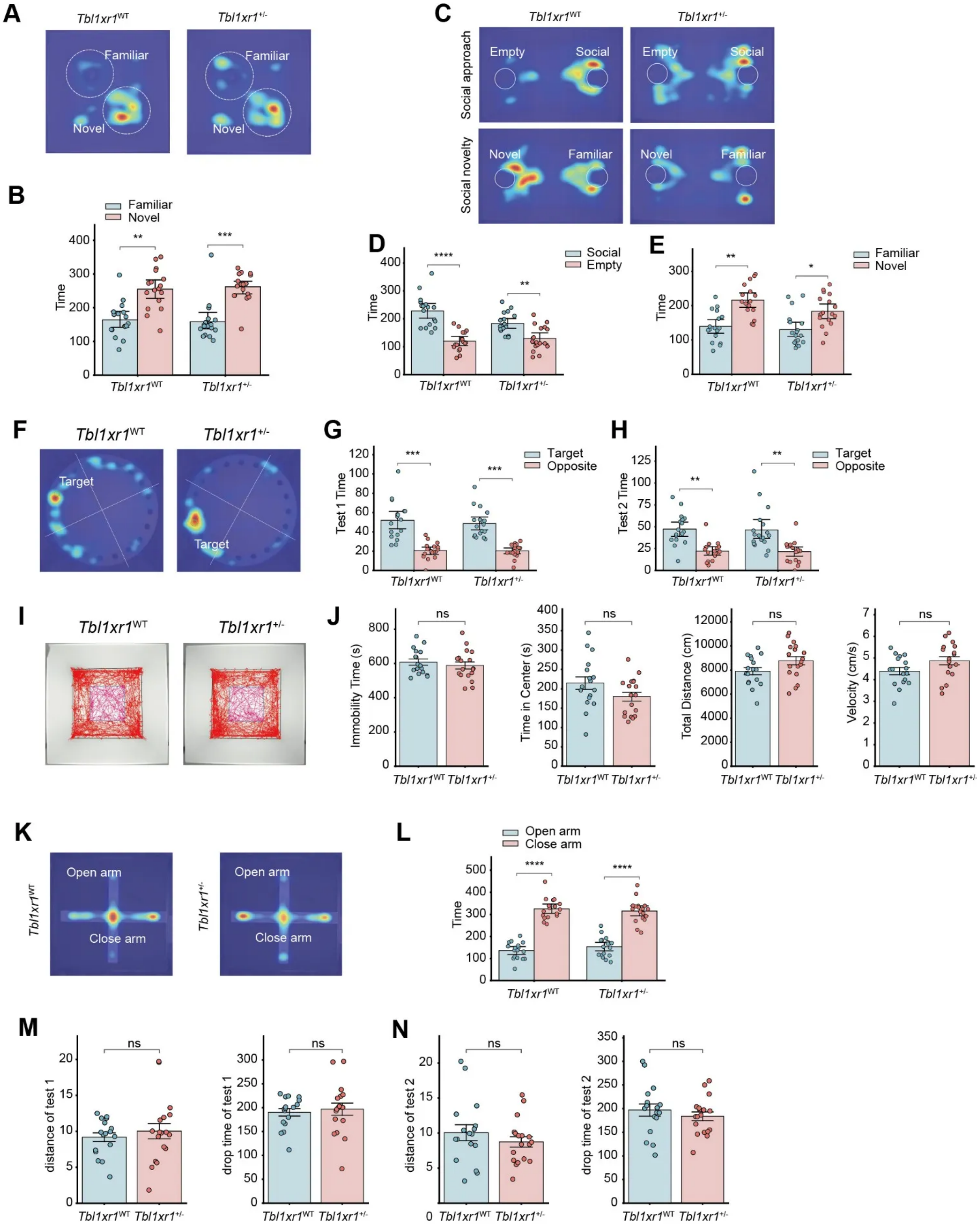

**Supplementary Figure S1. Object recognition, social preference, spatial memory, anxiety-related behavior, and motor performance in wild-type and *Tbl1xr1*$^{+/-}$ mice.**

**(A, B)** Novel object recognition. Heat maps **(A)** and time spent exploring the familiar (blue) and novel (pink) objects **(B)**.

**(C–E)** Three-chamber test. Heat maps show social approach (C, top) and social novelty preference (C, bottom). Graphs show time near a mouse (blue) versus an empty enclosure (pink) **(D)** and near a familiar (blue) versus a novel mouse (pink) **(E)**.

**(F–H)** Barnes maze. Heat maps identify the target quadrant **(F)**. Time in the target (blue) and opposite (pink) quadrants is shown for tests 1 **(G)** and 2 **(H)**.

**(I, J)** Open-field trajectories **(I)**, immobility time, center time, distance traveled, and mean velocity **(J)**. **(K, L)** Elevated plus maze heat maps **(K)** and time in the open (blue) and closed (pink) arms **(L)**.

**(M, N)** Rotarod distance and latency to fall in trials 1 **(M)** and 2 **(N)**.

Wild-type mice ($n = 17$) and *Tbl1xr1*$^{+/-}$ mice ($n = 18$) are shown in blue and pink, respectively, in J, M, and N. Dots represent mice. Bars show means ± SEM. Brackets compare conditions within genotypes **(B, D, E, G, H, L)** or genotypes **(J, M, N)**. Tukey’s test was used in B, G, H, J, L, M, and N. $*P < 0.05$, $**P < 0.01$, $***P < 0.001$, $****P < 0.0001$. ns, not significant.

### Supplementary Figure S2

**Supplementary Fig.2**

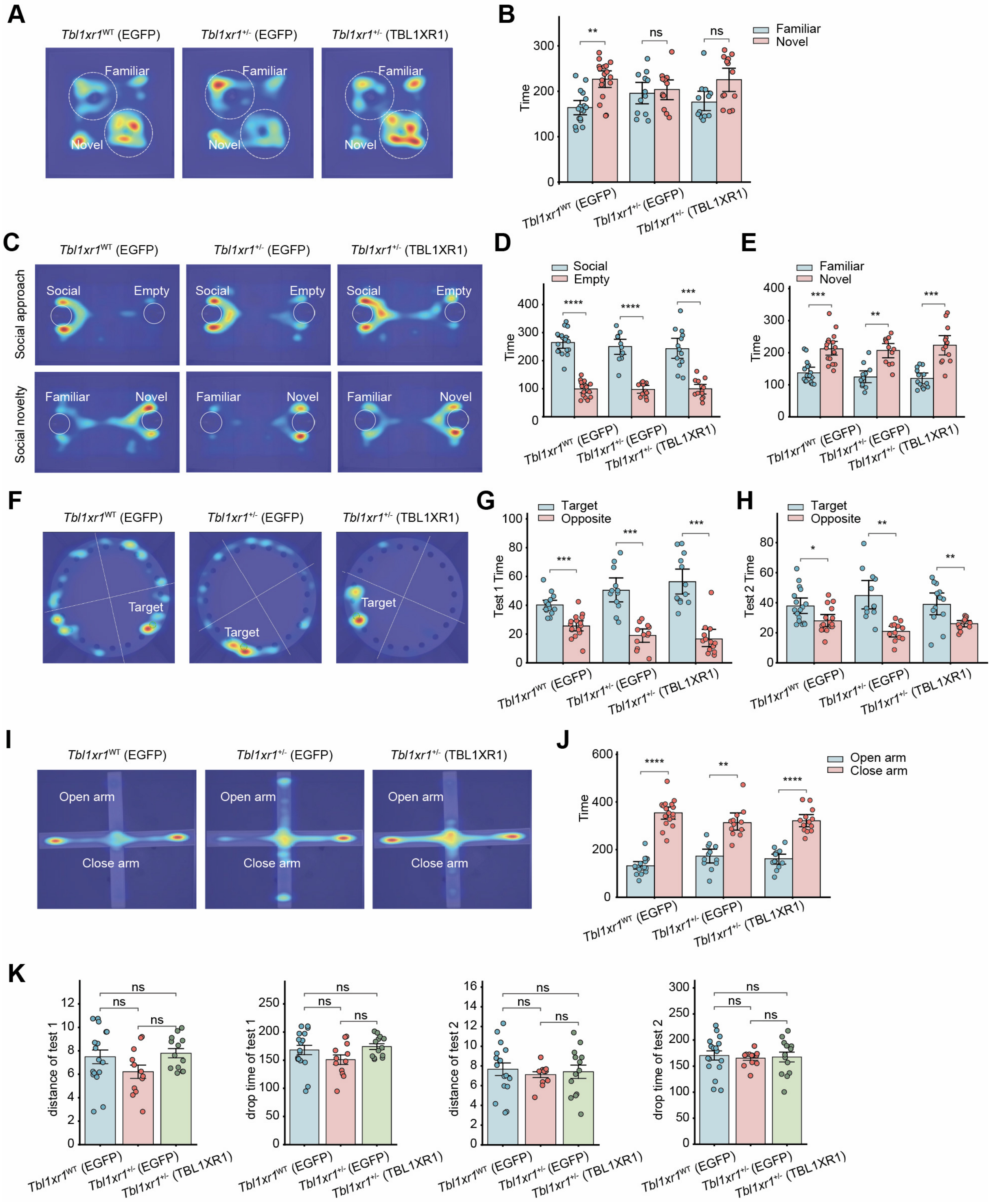

#### Supplementary Figure S2. Behavioral testing after postnatal *TBL1XR1* gene replacement.

Groups from left to right are EGFP-treated wild-type mice ($n = 17$), EGFP-treated $Tbl1xr1^{+/-}$ mice ($n = 12$), and *TBL1XR1*-treated $Tbl1xr1^{+/-}$ mice ($n = 13$). EGFP, enhanced green fluorescent protein.

**(A, B)** Novel object recognition. Heat maps **(A)** and exploration time for familiar (blue) and novel (pink) objects **(B)**.

**(C–E)** Three-chamber test. **(C)** Heat maps show social approach (top) and social novelty preference (bottom). Graphs show time near a mouse (blue) versus an empty enclosure (pink) **(D)** and near a familiar (blue) versus a novel mouse (pink) **(E)**.

**(F–H)** Barnes maze. Heat maps identify the target quadrant **(F)**. Graphs show time in the target (blue) and opposite (pink) quadrants in tests 1 **(G)** and 2 **(H)**.

**(I, J)** Elevated plus maze. Heat maps **(I)** and time in open (blue) and closed (pink) arms **(J)**.

**(K)** Rotarod distance and latency to fall for trials 1 and 2. Blue, pink, and green indicate the groups listed above, respectively.

Dots represent mice. Bars show means ± SEM. Brackets compare conditions within groups **(B, D, F, G, I, J)** or treatment groups **(K)**. Tukey’s test was used in B, D, F, G, and K. *$P < 0.05$, **$P < 0.01$, ***$P < 0.001$, ****$P < 0.0001$. ns, not significant.

### Supplementary Figure S3

#### Supplementary Fig.3

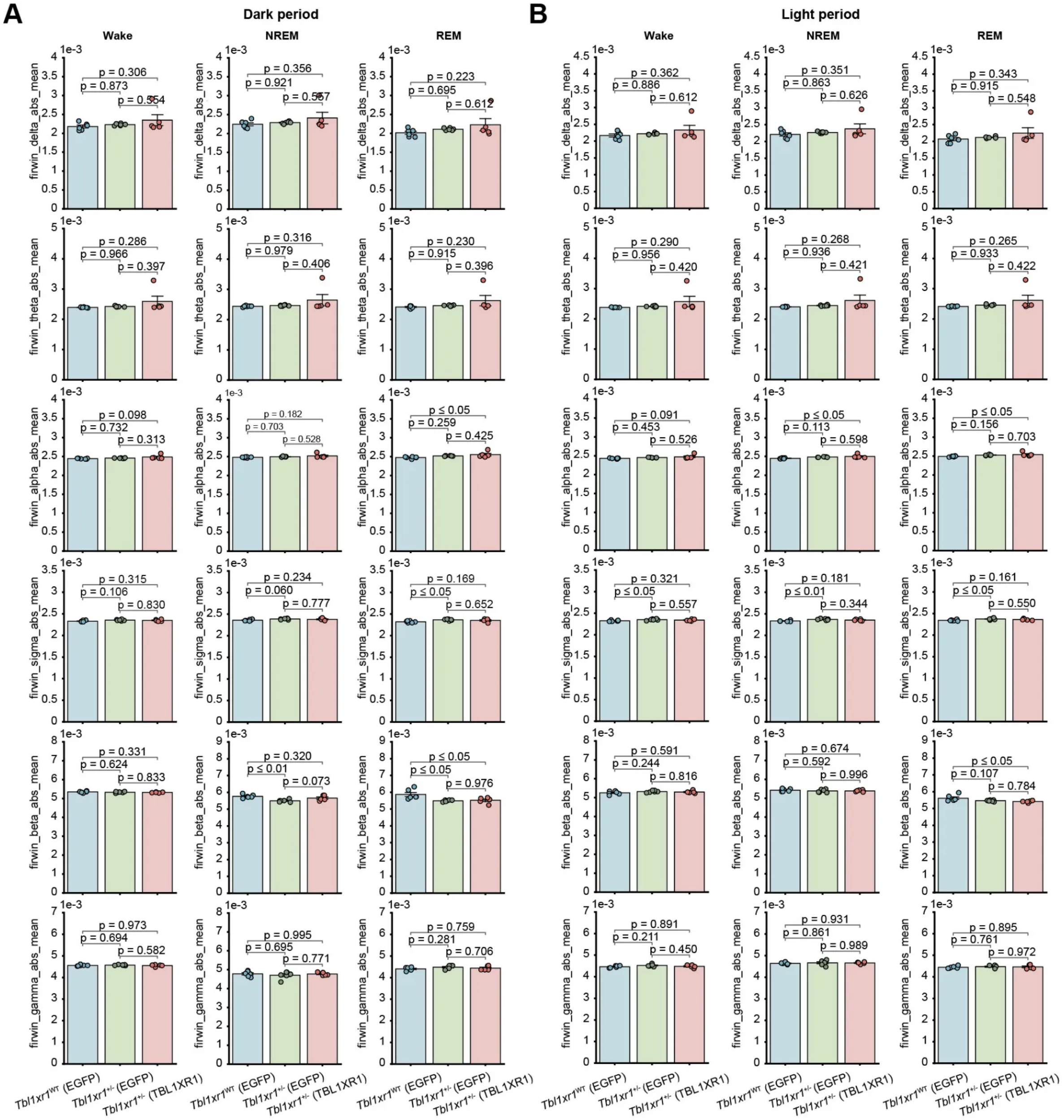

**Supplementary Figure S3. Mean absolute amplitude of bandpass-filtered EEG signals across vigilance states.**

**(A, B)** Dark **(A)** and light **(B)** phases of a 24-h EEG recording. Mean absolute amplitude was calculated by averaging absolute values of the filtered signal separately for each frequency band, vigilance state, and phase. Amplitudes are expressed in (V).

Columns show wakefulness, non–rapid eye movement (NREM) sleep, and rapid eye movement (REM) sleep. Rows show $\delta$, $\theta$, $\alpha$, $\sigma$, $\beta$, and $\gamma$ bands from top to bottom.

Bars from left to right show EGFP-treated wild-type mice (blue, $n = 6$), EGFP-treated *Tbl1xr1*$^{+/-}$ mice (green, $n = 6$), and *TBL1XR1*-treated *Tbl1xr1*$^{+/-}$ mice (pink, $n = 5$). Dots represent mice. Bars show means ± SEM. Groups were compared within each band, state, and phase by one-way ANOVA followed by Tukey’s test. Brackets show pairwise $P$ values.

### Supplementary Figure S4

#### Supplementary Fig.4

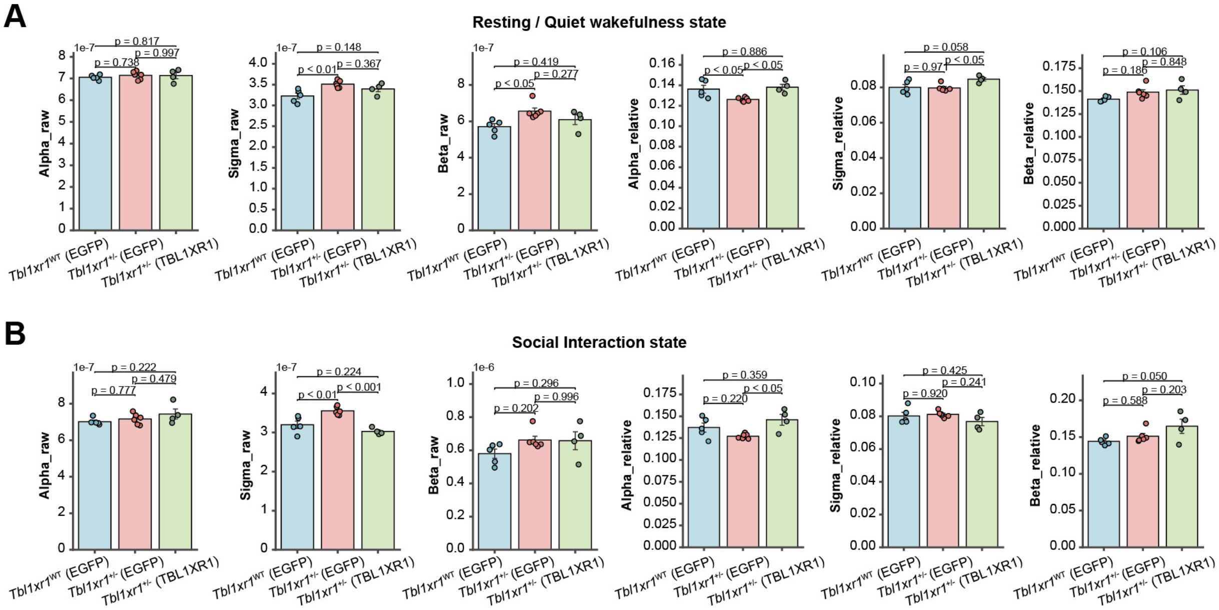


**Supplementary Figure S4. Absolute and relative α, θ, and δ power during quiet wakefulness and social interaction.**

**(A, B)** EEG band power during quiet wakefulness **(A)** and social interaction **(B)**. The first three graphs show absolute α, θ, and δ power ($µV^2$). The last three show relative power in the same order, calculated as the fraction of total power from 1 to 45 Hz.

Bars from left to right show EGFP-treated wild-type mice (pink, $n = 5$), EGFP-treated $Tbl1xr1^{+/−}$ mice (blue, $n = 6$), and *TBL1XR1*-treated $Tbl1xr1^{+/−}$ mice (green, $n = 4$). Dots represent mice. Bars show means ± SEM. Groups were compared within each state and band by one-way ANOVA followed by Tukey’s test. Brackets show pairwise $P$ values.

### Supplementary Figure S5

#### Supplementary Fig.5

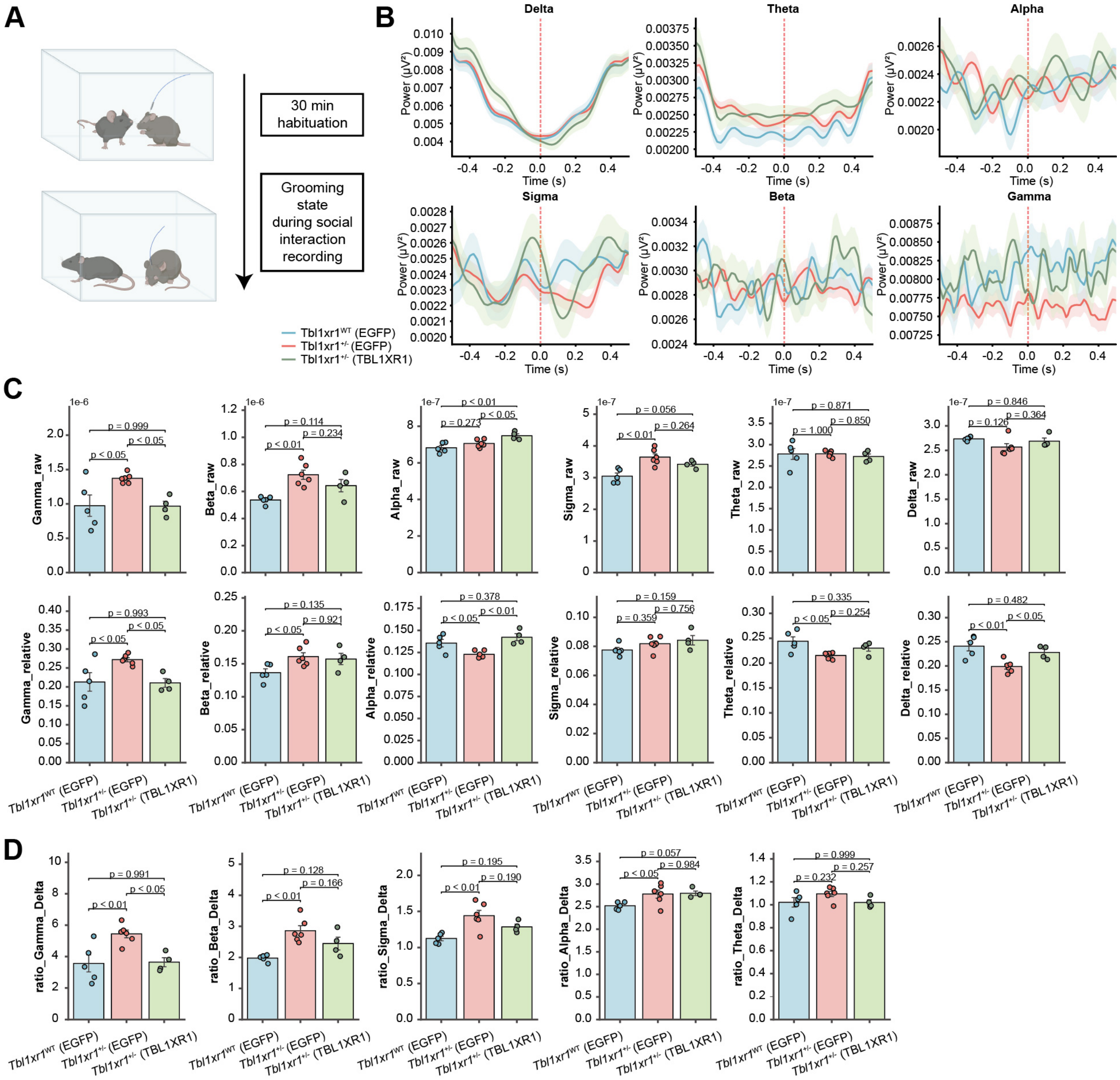

**Supplementary Figure S5. EEG power and frequency band ratios during self-grooming in the presence of a conspecific.**

**(A)** Self-grooming bouts were identified during a 30-min EEG recording that began when a conspecific entered the cage after habituation.

**(B)** Time courses of $\delta$, $\theta$, $\alpha$, $\sigma$, $\beta$, and $\gamma$ power ($\mu V^2$) from −0.5 to +0.5 s. The dashed red line marks initiation of self-grooming (time zero).

**(C–E)** Absolute ($\mu V^2$) and relative $\gamma$, $\beta$, and $\sigma$ power **(C)**, ratios of $\gamma$, $\beta$, $\sigma$, $\alpha$, and $\theta$ power to $\delta$ power **(D)**, and absolute and relative $\alpha$, $\theta$, and $\delta$ power **(E)**. Each measure was averaged over each complete bout from grooming onset to cessation. Relative power is the fraction of total power from 1 to 45 Hz.

The groups were EGFP-treated wild-type mice, EGFP-treated *Tbl1xr1*$^{+/-}$ mice, and *TBL1XR1*-treated *Tbl1xr1*$^{+/-}$ mice. Traces in B are blue, red, and green, respectively. Bars in C–E appear in the same order from left to right in pink, blue, and green. Brackets show pairwise *P* values. In group order, WT $n = 5$, HET $n = 6$, and HET treated $n = 4$ mice. Dots represent mice. Bars show means ± SEM. Groups were compared within each state and band by one-way ANOVA followed by Tukey’s test.
